# PEARL-Net: Pseudo-coarse Error-Augmented Residual Learning for Label-Efficient Retinal Boundary Segmentation

**DOI:** 10.64898/2026.12.28.777228

**Authors:** Yunfei Guan, Tiepei Zhu, Yaoshan Zhu, Huizhe Wang, Xiaofan Yang, Jinyu Li, Shangzhong Jin, Kaiyuan Liu

## Abstract

Accurate measurement of retinal layer thickness from optical coherence tomography (OCT) depends on precise boundary localization. We propose the Pseudo-coarse Error-Augmented Residual Learning Network (PEARL-Net), a label-efficient framework that combines cascaded boundary regression with contextual residual refinement. To train the refinement models with limited annotations, PEARL-Net perturbs annotated boundaries to simulate a range of coarse localization errors. Joint image–boundary augmentation further varies retinal morphology and appearance while preserving the annotated targets. On OCTA-500, PEARL-Net improved boundary localization relative to the reimplemented deep neural network regression (DNNR) baseline. Comparisons with U-Net, ReLayNet, and nnU-Net v2 showed advantages in layer thickness mean absolute error (MAE) and root mean square error (RMSE) under limited annotation, with consistently lower errors than U-Net and ReLayNet across the evaluated annotation budgets. Ablation experiments demonstrated the contribution of synthetic-error training to boundary refinement. Additional evaluations covered different OCT devices, fields of view, and pathological scans. These findings support synthetic-error-driven refinement for retinal layer segmentation and thickness measurement when annotated scans are scarce.

## Introduction

Optical coherence tomography (OCT) is widely used in ophthalmology for the diagnosis and monitoring of retinal diseases, enabling non-invasive assessment of retinal morphology and layer thickness (Laíns et al., 2021). Reliable quantification of retinal layer thickness depends on accurate localization of the corresponding anatomical boundaries. However, manual delineation of these boundaries is time-consuming and subject to inter-observer variability, particularly when processing densely sampled OCT volumes (Garvin et al., 2009). Accurate and efficient automated retinal layer segmentation is therefore essential for quantitative OCT analysis.

Deep learning has advanced automated OCT analysis, demonstrating both clinical potential in retinal disease assessment and improved accuracy in retinal layer segmentation (De Fauw et al., 2018; Tan et al., 2024). However, conventional fully supervised approaches generally require large annotated datasets to learn representative image features and achieve reliable generalization (Willemink et al., 2020). Obtaining such datasets remains challenging due to the need for expert annotations and the diversity of patient populations, pathological manifestations, and imaging conditions (Tajbakhsh et al., 2021). These limitations highlight the need for retinal layer segmentation methods that reduce dependence on manual annotations while maintaining accurate boundary localization.

Several approaches have been explored to reduce annotation requirements for OCT retinal layer segmentation. Conventional graph-search methods require no annotated training data and effectively identify boundaries with pronounced intensity gradients, but may struggle with interfaces exhibiting low inter-layer contrast (Chiu et al., 2010; Guo et al., 2018). Scribble-based weakly supervised methods reduce annotation costs, but sparse supervision may hinder the learning of fine boundary features (Han et al., 2026; Liu et al., 2025). Semi-supervised methods combine labeled and unlabeled images for training (Fazekas et al., 2025), but unreliable pseudo-labels, when used, may introduce erroneous supervision (Su et al., 2024). These limitations highlight the challenge of reducing annotation requirements while maintaining precise boundary localization for retinal layer thickness measurement. Rather than reducing the completeness of annotations or relying on additional unlabeled data, an alternative direction is to improve the utilization of limited fully annotated B-scans to achieve accurate boundary localization and reliable layer thickness measurements.

Deep neural network regression (DNNR) provides a promising basis for this setting. By reformulating retinal layer segmentation as a column-wise boundary regression problem, DNNR reduces computational complexity and dependence on large annotated datasets, while allowing each annotated B-scan to provide numerous training samples (Ngo et al., 2020). Direct boundary regression is also well suited to the layered anatomical organization of the retina and the requirements of layer thickness measurement (He et al., 2021). However, two limitations warrant further consideration. First, although column-wise regression yields numerous training samples, their morphological and appearance diversity remains constrained by the limited source B-scans, which may restrict model generalization (Zhang et al., 2025). Second, column-wise regression does not explicitly model spatial dependencies between neighboring A-scans, which may limit boundary localization accuracy when local image evidence is weakened by low contrast, noise, or artifacts (Xie et al., 2023). Taken together, these limitations suggest that, despite its label efficiency, DNNR remains constrained by insufficient training sample diversity and limited spatial context modeling, particularly under extremely limited annotation.

To address these limitations, we propose the Pseudo-coarse Error-Augmented Residual Learning Network (PEARL-Net), a label-efficient retinal layer segmentation framework that combines cascaded boundary regression with contextual residual refinement. Building on DNNR-based coarse localization, PEARL-Net employs joint image–boundary augmentation to diversify retinal morphology, layer thickness, and image appearance, and introduces bidirectional gated recurrent units (BiGRUs) to exploit spatial context for residual correction. Under limited annotation, residual supervision derived from measured localization errors may cover only a narrow range of error patterns. We therefore introduce controlled boundary perturbations to generate pseudo-coarse curves with diverse localization errors, enabling synthetic-error training of the BiGRUs for contextual residual correction. On OCTA-500, PEARL-Net trained on two annotated B-scans achieved a boundary mean absolute error (MAE) of 1.0478 pixels, averaged across the six boundaries, on 31,750 test B-scans, a reduction of 69.1% relative to the reimplemented DNNR. Ablation experiments showed that synthetic-error training reduced boundary MAE and thickness MAE by 42.1% and 55.3%, respectively, compared with measured-error training under the same augmentation scheme. Further experiments demonstrated the advantages of PEARL-Net in layer thickness measurement under limited annotation and its applicability across different OCT acquisition settings.

## 2. Methods

### 2.1. Datasets

We used OCTA-500 for the primary experiments and five external OCT acquisition settings for additional evaluation. Image dimensions are reported as height × width.

#### OCTA-500

We used structural OCT volumes acquired with an Optovue RTVue-XR system over a 6 mm × 6 mm field of view (Li et al., 2024). Each volume comprised 400 B-scans (640 × 400 pixels) with six annotated boundaries: inner limiting membrane (ILM), inner plexiform layer (IPL), outer plexiform layer (OPL), photoreceptor inner/outer segment junction (IS/OS), retinal pigment epithelium (RPE), and Bruch’s membrane (BM). The main comparison and ablation experiments used two annotated B-scans from one healthy subject for training, 120 B-scans from four other subjects for validation, and 31,750 B-scans from 86 subjects for testing. The annotation-budget comparison used 31,511 B-scans from 85 subjects. For pathological evaluation, a separate PEARL-Net model trained on two annotated B-scans from one healthy subject was evaluated on 5,372 B-scans from 199 subjects with diabetic retinopathy (DR), choroidal neovascularization (CNV), central serous chorioretinopathy (CSC), age-related macular degeneration (AMD), and other pathologies.

#### TowardPi

Structural B-scans were obtained from the Second Affiliated Hospital, Zhejiang University School of Medicine, and acquired using a TowardPi swept-source OCT system with two nominal fields of view: 6 mm × 6 mm and 24 mm × 24 mm. The corresponding image dimensions were 777 × 1,024 and 1,213 × 2,558 pixels, respectively. Images from both acquisition settings contained seven annotated retinal boundaries. The use of these data was approved by the institutional ethics committee.

#### JHU

B-scans from healthy eyes from the Johns Hopkins University (JHU) dataset were acquired using Heidelberg Spectralis OCT over a nominal 6 mm × 6 mm field of view (He et al., 2019). Images measured 496 × 1,024 pixels and contained nine annotated boundaries.

#### OCT5k

B-scans from healthy eyes were acquired using Heidelberg Spectralis OCT over an 8.9 mm × 7.4 mm field of view (Arikan et al., 2025). The released images measured 512 × 512 pixels and contained five annotated boundaries.

#### OCTRIMA2015

We used healthy Heidelberg Spectralis OCT images from OCTRIMA2015 (Tian et al., 2015). The released images measured 496 × 610 pixels and contained eight annotated boundaries.

### 2.2. Overview of PEARL-Net

PEARL-Net combines coarse boundary localization with synthetic-error-driven contextual residual refinement (Fig. 1). Let *I* ∈ ℝ^*H*×*W*^ denote an OCT B-scan of height *H* and width *W*, with lateral coordinate *x* ∈ {0, …, *W* − 1} and axial coordinate *y* ∈ {0, …, *H* − 1} increasing downwards. Each column is an A-scan. For *L* annotated boundaries, *y*_*l*_(*x*) ∈ [0, *H* − 1] denotes the annotated axial position of boundary *l* ∈ {1, …, *L*} at column *x*. The following formulation is presented for the six OCTA-500 boundaries, ordered from ILM (L1) to BM (L6). Given a coarse estimate 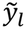, the residual target and corrected boundary are defined as

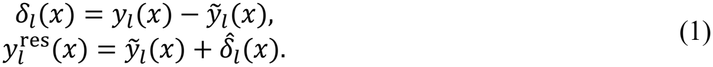

**Figure 1.**
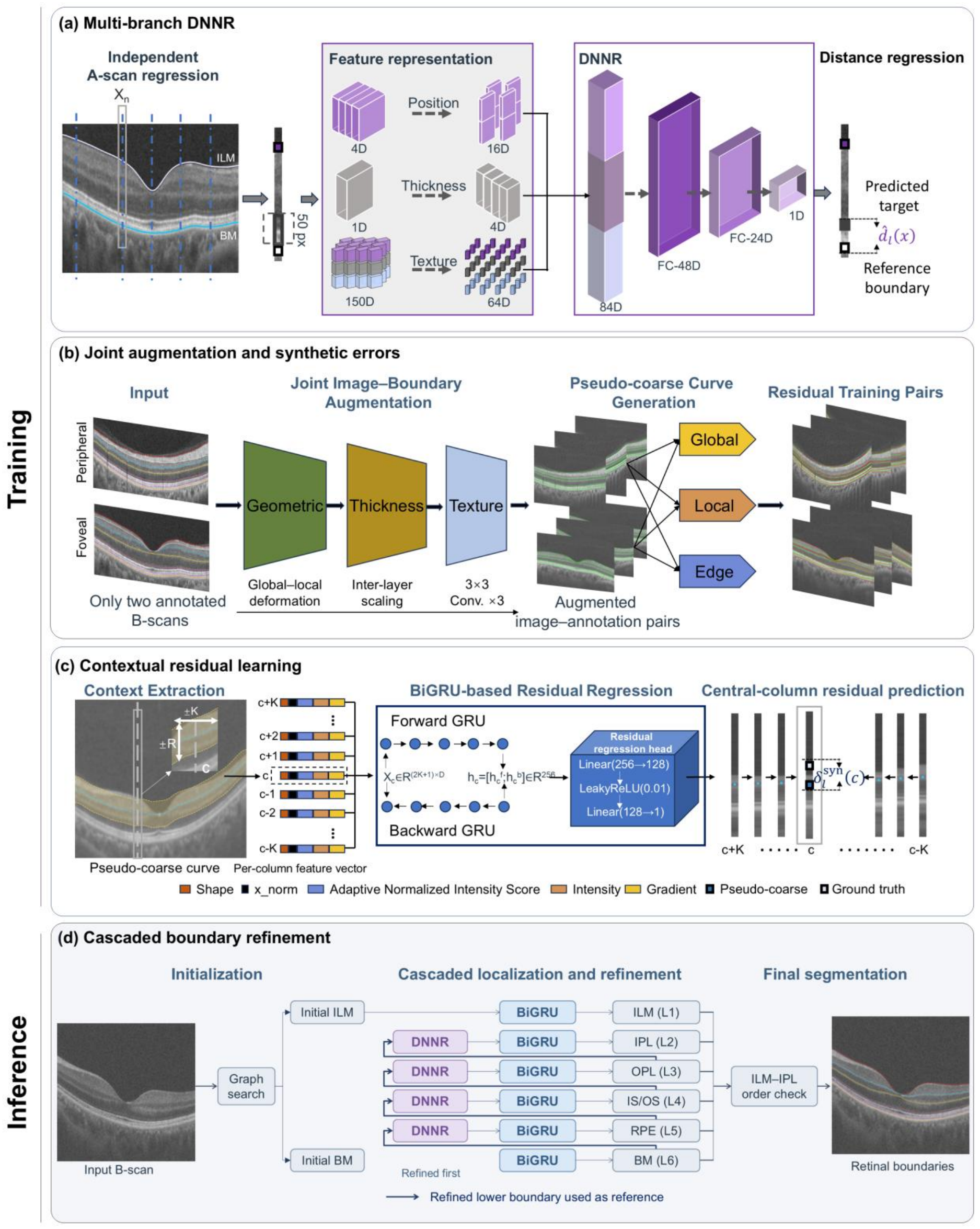
Overview of the PEARL-Net framework, comprising training (a–c) and inference (d). (a) Multi-branch DNNRs integrate local texture, positional and retinal thickness features to regress reference-to-target boundary distances. (b) Joint image–boundary augmentation and controlled boundary perturbations generate diverse residual training samples from two annotated B-scans. (c) Boundary-specific BiGRUs exploit spatial context from neighboring A-scans to learn center-column residual prediction. (d) During inference, graph search initializes ILM and BM, followed by cascaded boundary localization and refinement using the trained DNNRs and BiGRUs. Refined lower boundaries serve as references for subsequent localization.

Here, *δ*_*l*_ denotes the target residual displacement,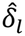 denotes its predicted value, and 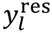 denotes the corrected curve before smoothing.

The coarse localization and residual refinement models are trained independently. For coarse localization, multi-branch DNNRs learn to regress distances from adjacent lower reference boundaries to target boundaries (Section 2.3; Fig. 1a). For residual refinement, joint image–boundary augmentation first diversifies retinal morphology and image appearance while preserving image–annotation correspondence (Section 2.4; Fig. 1b). The augmented annotations *y*_*l*_ are then perturbed to generate pseudo-coarse curves 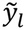 and corresponding residual targets (Section 2.5; Fig. 1b). Together with the augmented images, these constitute training samples for boundary-specific BiGRUs, which exploit spatial context from neighboring A-scans to predict center-column residuals (Section 2.5; Fig. 1c). During inference, graph search initializes ILM and BM, and the trained DNNRs and BiGRUs perform cascaded boundary localization and refinement, with refined lower boundaries guiding subsequent localization (Section 2.6; Fig. 1d).

### 2.3. Coarse boundary localization

All B-scans are denoised using nonlinear complex diffusion before augmentation or inference (Gilboa et al., 2004). Hereafter, *I* denotes the denoised image. We initialize BM (L6) and ILM (L1) using boundary-specific dynamic-programming searches (Chiu et al., 2010; Guo et al., 2018). An approximate ILM position estimated from vitreous background intensity constrains BM localization, which subsequently guides ILM localization. To mitigate interference from the hyperreflective retinal nerve fiber layer (RNFL), both boundaries are re-estimated once if their separation is excessively small. The resulting curves are smoothed using median and Savitzky–Golay filters.

The original DNNR formulates retinal boundary localization as column-wise distance regression from an adjacent reference boundary using adaptive normalized intensity scores, intensity and vertical gradient (Ngo et al., 2020). We extend this framework with positional and retinal thickness features to complement local texture information (Fig. 1a). For OCTA-500, **adaptive normalized intensity scores**, intensity and vertical Sobel gradient are extracted from 50 axial samples above the reference boundary, forming a 150-dimensional texture vector. The four-dimensional positional feature vector *p*(*x*) is defined as

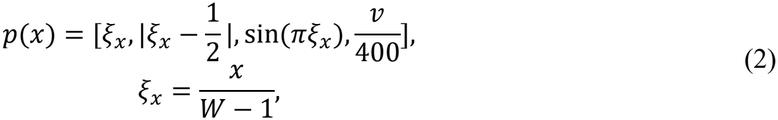

where *ξ*_*x*_ denotes the normalized lateral coordinate and *v* denotes the B-scan index within the volume, which contains 400 B-scans. Retinal thickness is represented by a scalar feature (*y*_6_(*x*) − *y*_1_(*x*)) /100 during training. The three feature groups are separately encoded by multilayer perceptron branches and concatenated for distance regression.

Four boundary-specific regressors are independently trained for L2–L5 using manually annotated target boundaries and their adjacent lower boundaries as references. For *l* ∈ {2,3,4,5}, the reference-to-target distance regression target 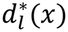 is defined as

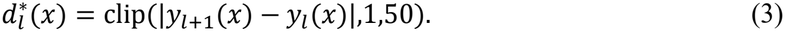

Here, clip constrains the target distance to the range of 1–50 pixels. The regressors are optimized by minimizing the mean squared distance error. Subtracting the predicted distances 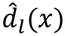 from their respective reference boundaries yields coarse boundary estimates for subsequent residual refinement (Fig. 1d).

### 2.4. Joint image–boundary augmentation

To improve morphological and appearance diversity under limited annotation, we jointly augment entire OCT B-scans and their boundary annotations through three sequential transformations: common shape deformation, independent layer-thickness variation, and texture transformation. The geometric transformations preserve spatial correspondence between the image and all annotated boundaries. For common shape deformation, we combine global tilt and bending with localized Gaussian displacements (Lu et al., 2025) to vary retinal morphology while preserving inter-boundary distances:

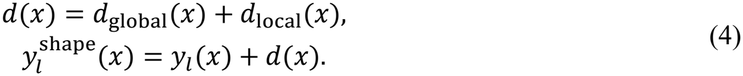

Here, *d*_*global*_(*x*) and *d*_*local*_(*x*) denote the global and local axial displacement components, respectively, *d*(*x*) denotes their combined displacement field, and 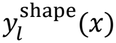 denotes the shape-transformed boundary. The same displacement field is applied to all boundary annotations, with corresponding image deformation performed through inverse mapping and bilinear interpolation.

Since common deformation preserves inter-boundary distances, we further introduce independent layer-thickness variation to diversify retinal anatomy. Each of the five inter-boundary intervals is independently scaled while keeping L1 fixed at its shape-transformed position. Let 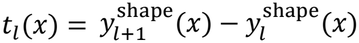 denote the layer thickness after common shape deformation. The thickness-transformed boundaries 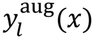 are constructed recursively as

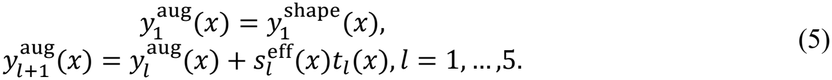

where 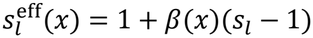 is the effective thickness scale, *s*_*l*_ is the independently sampled thickness scale, and *β*(*x*) ∈ [0,1] is the blending factor. To avoid excessive deformation in thin retinal regions, the blending factor *β*(*x*) suppresses thickness scaling across all layers at columns containing very small inter-boundary gaps and provides smooth transitions to neighboring columns. The corresponding image content is stretched or compressed through piecewise axial mapping to maintain image–boundary alignment.

For texture transformation, we superimpose weighted responses from three independently sampled 3 × 3 random convolution kernels onto the geometrically transformed image (Choi et al., 2023). The kernels are centrally weighted, mean-centered, and normalized to unit Euclidean norm. This transformation diversifies local image texture without altering boundary positions.

### 2.5. Synthetic-error-driven contextual residual learning

#### 2.5.1. Pseudo-coarse curve generation

Joint image–boundary augmentation expands anatomical and appearance diversity but does not directly control the diversity of localization errors. Moreover, localization errors measured on augmented images may not adequately represent those encountered in real OCT scans. We therefore perturb the augmented annotations in a controlled manner to generate pseudo-coarse curves with diverse and plausible localization errors (Fig. 2). The synthetic errors comprise global deviations (translation, tilt and oscillation), local deviations (semicircular, Gaussian and segment offsets), and edge drift. These components are randomly combined to generate boundary-specific raw localization errors 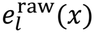:

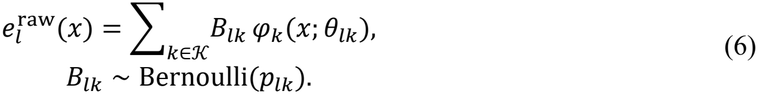

where *K* denotes the set of error components, *φ*_*k*_(*x*; *θ*_*lk*_) denotes the *k* -th error component with randomly sampled boundary-specific parameters *θ*_*lk*_, and *B*_*lk*_ is a binary variable controlling its independent activation with probability *p*_*lk*_. The boundary-specific error parameters are calibrated against observed localization errors on the validation set and fixed before testing.

**Figure 2.**
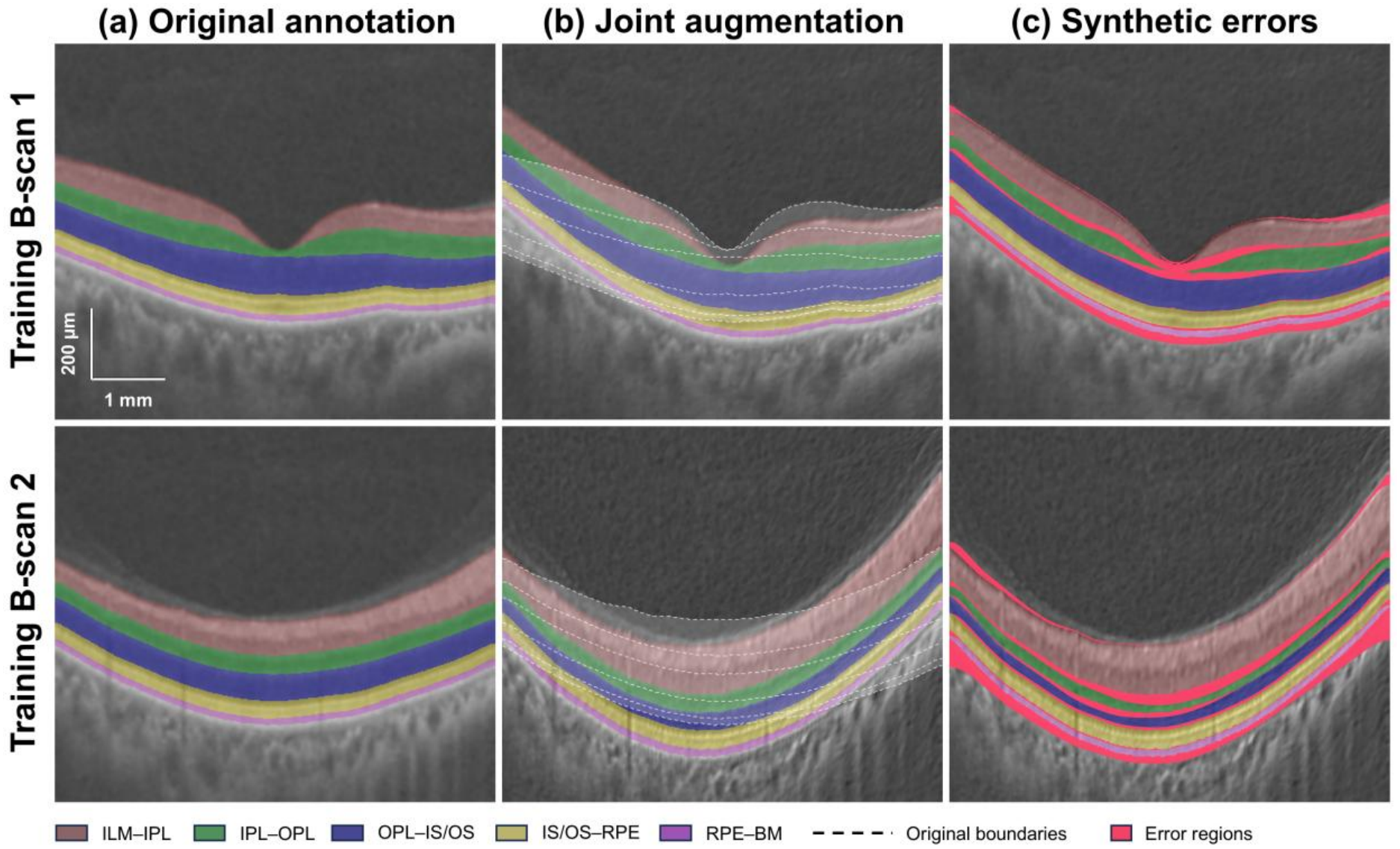
Joint augmentation and synthetic boundary perturbations diversify retinal morphology, image appearance and localization errors. The two rows correspond to the two annotated source B-scans. Columns show (a) original annotations, (b) joint image–boundary augmentation, and (c) synthetic localization errors. Colored overlays denote retinal regions, dashed curves in (b) indicate the original boundaries, and bright pink regions in (c) highlight synthetic localization errors. The horizontal and vertical scale bars represent 1 mm and 200 μm, respectively. ILM, inner limiting membrane; IPL, inner plexiform layer; OPL, outer plexiform layer; IS/OS, photoreceptor inner/outer segment junction; RPE, retinal pigment epithelium; BM, Bruch’s membrane.

The sampled errors are constrained in magnitude and added to the augmented annotations. The resulting curves are smoothed and constrained again to obtain the final pseudo-coarse curves 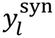.

The corresponding synthetic residual targets 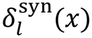 are defined as

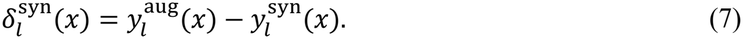

#### 2.5.2. Contextual residual regression

To overcome the limited spatial context of column-wise regression, we employ BiGRUs (Cho et al., 2014; Schuster and Paliwal, 1997) to model spatial dependencies between neighboring A-scans for residual prediction. For a target column *c*, we extract vertical profiles from 2*K*_*l*_ + 1 columns centered at *c*, each centered axially at its rounded coarse-boundary position *q*_*j*_, where *j* = −*K*_*l*_, …, *K*_*l*_ denotes the lateral offset from *c*. Each profile contains 2*R*_*l*_ + 1 axial samples. Here, *K*_*l*_ and *R*_*l*_ denote the lateral and axial half-window sizes, respectively. Normalized intensity, vertical gradient and **adaptive normalized intensity scores** are extracted to form three image-profile vectors. This curve-centered sampling provides fixed-size local representations regardless of boundary curvature.

However, independently centering each column removes explicit information about their relative axial positions. To retain coarse-boundary morphology, we establish a shared local reference through quartic least-squares fitting:

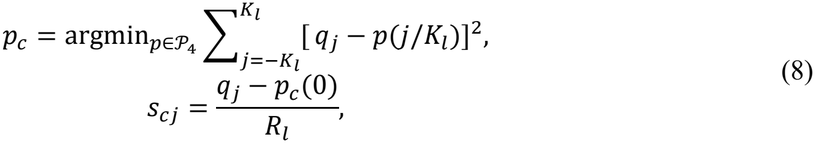

where 𝒫_4_ denotes the space of polynomials of degree at most four, and *p*_*c*_ denotes the fitted local polynomial using the normalized lateral offset *j*/*K*_*l*_. The fitted center value *p*_*c*_(0) serves as a common axial reference, while *s*_*cj*_ explicitly encodes the normalized relative axial position of each column without altering the sampled image profiles. The three image-profile vectors are concatenated with the shape feature *s*_*cj*_ and normalized lateral position, forming an input sequence 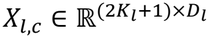, where *D*_*l*_ = 3(2*R*_*l*_ + 1) + 2.

The feature sequence is processed by a single-layer BiGRU to integrate spatial context from both lateral directions. A regression head predicts the center-column residual from its contextual representation, with the residual target normalized by a boundary-specific scale. A separate residual model is trained for each boundary using its corresponding synthetic image–curve pairs.

### 2.6. Cascaded boundary refinement

During inference, graph search initializes the ILM (L1) and BM (L6), while multi-branch DNNRs localize the intermediate boundaries (L2–L5). Each coarse boundary is refined by its corresponding BiGRU using the contextual representation described in Section 2.5.2 (Fig. 1c). To mitigate error propagation between successive boundaries, coarse localization and residual refinement are performed alternately within the cascade. Let *g*_1_ and *g*_6_ denote the initial ILM and BM curves after smoothing. BM is refined first to obtain 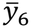, and the retinal thickness feature shared by the four DNNRs is computed as 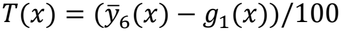.

The intermediate boundaries are sequentially localized and refined from L5 to L2:

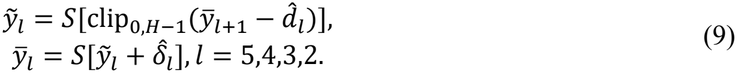

where 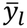 denotes the refined boundary after residual correction and smoothing, clip_0,*H*−1_ constrains the axial positions to the valid image range, and *S* denotes median filtering followed by Savitzky–Golay smoothing. The residual displacement 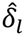 predicted by the corresponding BiGRU is rescaled to pixel units. Each DNNR uses the refined lower boundary 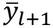 as its reference. The initial ILM is independently refined by its corresponding BiGRU at the final stage. The anatomical ordering of the ILM and IPL is checked and corrected if necessary.

### 2.7. Experimental setup and evaluation

DNNRs and BiGRUs were independently trained in PyTorch using stochastic gradient descent (SGD) and Adam, respectively. For each boundary in the two-scan setting, 500 augmented images were generated per annotated B-scan, with 80 contextual windows per image and an 80:20 image-level training–validation split. An independent validation set of 120 annotated OCTA-500 B-scans was used for synthetic-error calibration and pixel-wise baseline checkpoint selection.

PEARL-Net was compared with the reimplemented DNNR (Ngo et al., 2020) under identical training scans and graph-search initialization, and with U-Net (Ronneberger et al., 2015), ReLayNet (Roy et al., 2017), and nnU-Net v2 (Isensee et al., 2021) at matched annotation budgets of 2, 5, 20, 40, 80, 160, and 256 B-scans. Traditional baselines included a graph-search method (Chiu et al., 2010) and a probabilistic model (Rathke et al., 2014), the latter pretrained on 595 external annotated B-scans. Training-source sensitivity was assessed using two models, each trained on B-scans 40 and 200 from a different healthy OCTA-500 subject, and evaluated on a common test set of 7,308 B-scans from 20 other subjects.

Ablation experiments compared the modified DNNR with four BiGRU refinement configurations combining measured or synthetic errors with or without joint image–boundary augmentation, using identical annotated training scans and test data.

Evaluation metrics included mean absolute error (MAE) and root mean square error (RMSE) for both boundary localization and layer thickness, as well as the Dice coefficient for regional overlap. Pathological evaluation additionally included the population standard deviation of signed boundary errors (predicted minus annotated positions) across A-scans. Thickness was derived from floating-point boundary differences for the DNNR comparison and ablation, and column-wise regional pixel counts for annotation-budget and traditional comparisons. Metrics were pooled across valid columns or regional pixel counts and averaged equally across boundaries or regions for the DNNR comparison, ablation, and annotation-budget comparison. Training-source sensitivity and pathological evaluation used equal subject-level averaging. Statistical significance was assessed using subject-level two-sided paired Wilcoxon signed-rank tests with Holm correction (adjusted *p* < 0.05).

## 3. Results

### 3.1. Improved boundary localization on OCTA-500

To assess whether PEARL-Net improves boundary localization with only two annotated training B-scans, we compared its performance with that of the reimplemented DNNR. In the B-scan acquired farther from the foveal center, the DNNR estimate of Bruch’s membrane deviated locally from the manual annotation, whereas PEARL-Net provided a more accurate boundary prediction (Fig. 3a). In the parafoveal B-scan, the DNNR estimate of the IPL approached the OPL locally, narrowing the IPL–OPL region. The spacing between these boundaries in the PEARL-Net prediction was closer to that in the manual annotation (Fig. 3b). Near the foveal depression, the DNNR estimate showed an irregular bend in the IPL contour, which was less pronounced in the PEARL-Net prediction (Fig. 3c).

**Figure 3.**
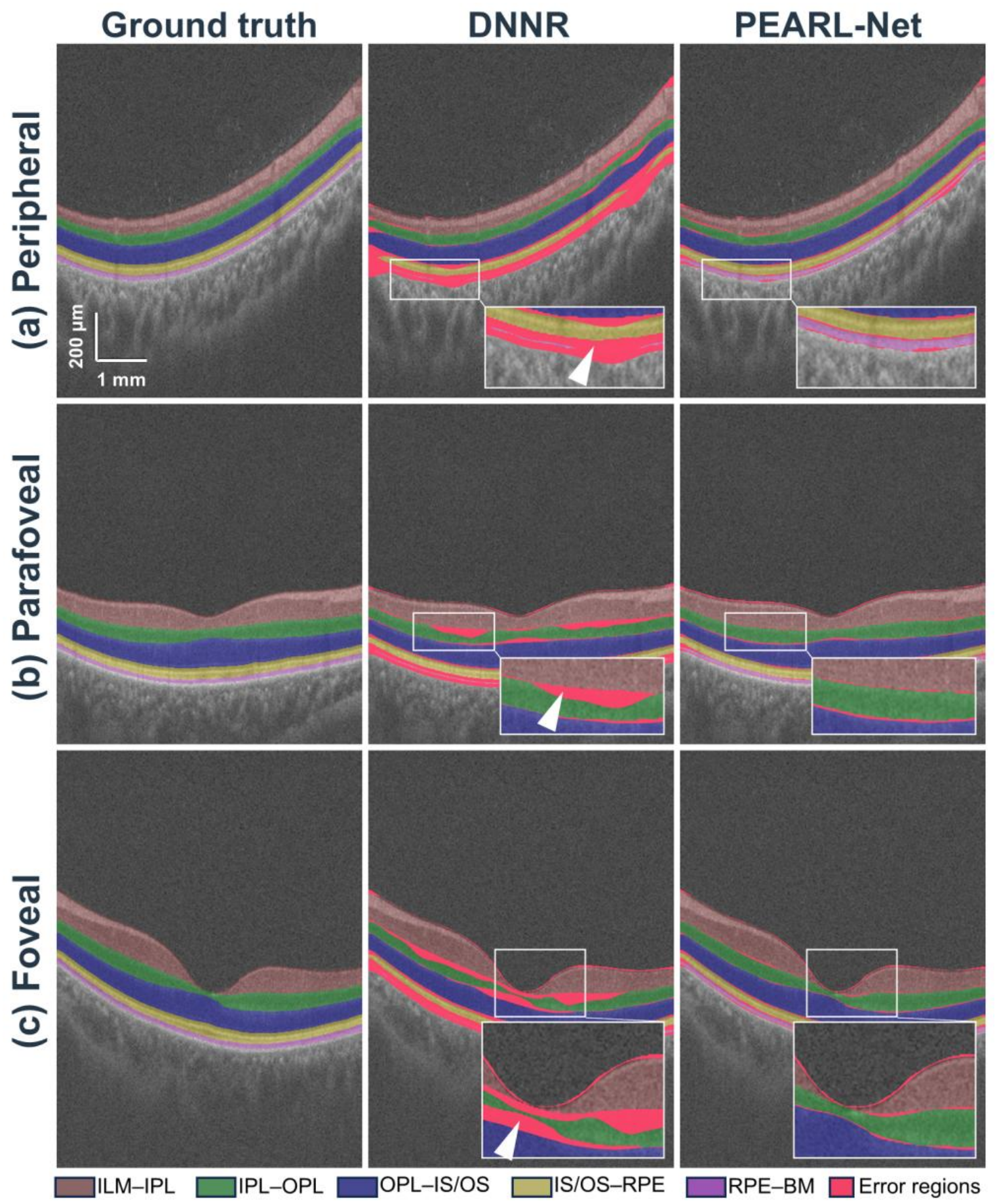
Compared with DNNR, PEARL-Net shows reduced peripheral boundary deviations (a), more accurate parafoveal layer spacing (b), and improved foveal contours (c) in representative OCTA-500 B-scans. Columns show manual annotations, DNNR predictions, and PEARL-Net predictions. Semi-transparent colors denote the five retinal regions identified in the legend. White boxes indicate regions displayed at twofold magnification. Bright pink marks pixel-wise disagreements between predicted and annotated region labels. White arrowheads highlight representative local disagreements. The horizontal and vertical scale bars represent 1 mm and 200 μm, respectively, and apply to all main images.

On 31,750 OCTA-500 test B-scans from 86 subjects, PEARL-Net reduced mean boundary MAE by 69.1% compared with the reimplemented DNNR, from 3.3915 to 1.0478 pixels (*p* < 0.001). Mean boundary RMSE decreased from 4.3007 to 1.5823 pixels (*p* < 0.001). Both errors were lower with PEARL-Net at all six boundaries (all *p* < 0.001, Table 1). Compared with DNNR, PEARL-Net increased mean Dice from 0.6891 to 0.9091 (*p* < 0.001) and reduced mean layer thickness MAE from 3.1503 to 1.2023 pixels (*p* < 0.001). Dice was higher and thickness MAE was lower in all five retinal regions (all *p* < 0.001, Table 2). These results demonstrate that PEARL-Net improves boundary localization and layer thickness measurement compared with DNNR using only two annotated training B-scans.

**Table 1.** Boundary localization errors on OCTA-500. MAE and RMSE are reported in pixels for six retinal boundaries on 31,750 B-scans from 86 subjects. The mean gives equal weight to each boundary. Asterisks indicate significant differences from DNNR based on two-sided paired Wilcoxon signed-rank tests at the subject level (*p* < 0.05).

| **Boundary** | **MAE (pixels)** |  | **RMSE (pixels)** |  |
|  | **DNNR** | **PEARL-Net** | **DNNR** | **PEARL-Net** |
|---|---|---|---|---|
| ILM | 1.0104 | **0.8581<sup>\*</sup>** | 1.5360 | **1.1405<sup>\*</sup>** |
| IPL | 3.9542 | **1.2360<sup>\*</sup>** | 5.8259 | **1.9182<sup>\*</sup>** |
| OPL | 1.9341 | **1.1262<sup>\*</sup>** | 3.2595 | **1.8544<sup>\*</sup>** |
| IS/OS | 1.8827 | **1.0083<sup>\*</sup>** | 2.8020 | **1.3860<sup>\*</sup>** |
| RPE | 6.1846 | **1.1791<sup>\*</sup>** | 6.6136 | **1.7409<sup>\*</sup>** |
| BM | 5.3826 | **0.8792<sup>\*</sup>** | 5.7672 | **1.4535<sup>\*</sup>** |
| **Mean** | 3.3915 | **1.0478<sup>\*</sup>** | 4.3007 | **1.5823<sup>\*</sup>** |

**Table 2.**
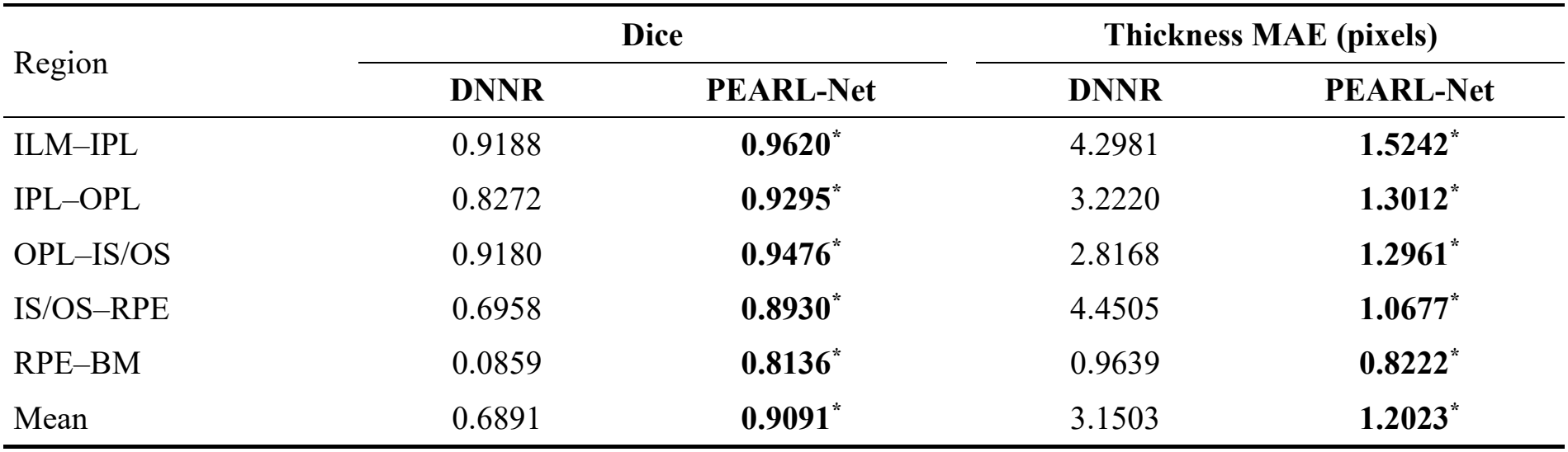
Regional overlap and layer thickness errors on OCTA-500. Dice and thickness MAE are reported for five retinal regions on 31,750 B-scans from 86 subjects. Thickness MAE is expressed in pixels. The mean gives equal weight to each region. Asterisks indicate significant differences from DNNR based on two-sided paired Wilcoxon signed-rank tests at the subject level (*p* < 0.05).

### 3.2. Largest performance gains from synthetic-error supervision

To identify the main source of performance gains, we examined the contributions of synthetic-error supervision and joint image–boundary augmentation. Adding BiGRU refinement trained on errors measured from the two original training B-scans did not reduce the overall localization errors. Boundary MAE increased from 3.5629 to 5.3006 pixels, and boundary RMSE and thickness MAE also increased, while Dice increased slightly from 0.6742 to 0.6843 (Table 3).

**Table 3.** Quantitative results of the ablation study on OCTA-500 dataset. Boundary MAE, boundary RMSE, Dice, and thickness MAE are reported for the five configurations evaluated on 31,750 B-scans from 86 subjects. Error metrics are expressed in pixels. The complete PEARL-Net model (V) served as the reference for configurations I–IV. Asterisks indicate significant differences from this reference (*p* < 0.05).

| **Group** | **Configuration** | **Boundary MAE (pixels)** | **Boundary RMSE (pixels)** | **Dice** | **Thickness MAE (pixels)** |
|---|---|---|---|---|---|
| I | DNNR coarse cascade | 3.5629<sup>*</sup> | 4.4054<sup>*</sup> | 0.6742<sup>*</sup> | 2.9035<sup>*</sup> |
| II | DNNR + BiGRU (measured errors) | 5.3006<sup>*</sup> | 6.3717<sup>*</sup> | 0.6843<sup>*</sup> | 5.3573<sup>*</sup> |
| III | DNNR + BiGRU (synthetic errors) | 1.1604<sup>*</sup> | 1.6984<sup>*</sup> | 0.8898<sup>*</sup> | 1.3721<sup>*</sup> |
| IV | DNNR + BiGRU (augmentation + measured errors) | 1.8102<sup>*</sup> | 3.3416<sup>*</sup> | 0.8539<sup>*</sup> | 2.6876<sup>*</sup> |
| V | PEARL-Net (augmentation + synthetic errors) | **1.0478** | **1.5823** | **0.9091** | **1.2023** |

Synthetic-error training yielded lower errors and closer visual agreement with the manual annotation than measured-error training (Fig. 4 and Table 3). Without image augmentation, synthetic-error refinement achieved lower boundary MAE than measured-error refinement with augmentation (1.1604 versus 1.8102 pixels). Under the same augmentation scheme, replacing measured errors with synthetic errors reduced boundary MAE from 1.8102 to 1.0478 pixels and thickness MAE from 2.6876 to 1.2023 pixels, corresponding to reductions of 42.1% and 55.3%, respectively. Dice increased from 0.8539 to 0.9091 (Table 3).

**Figure 4.**
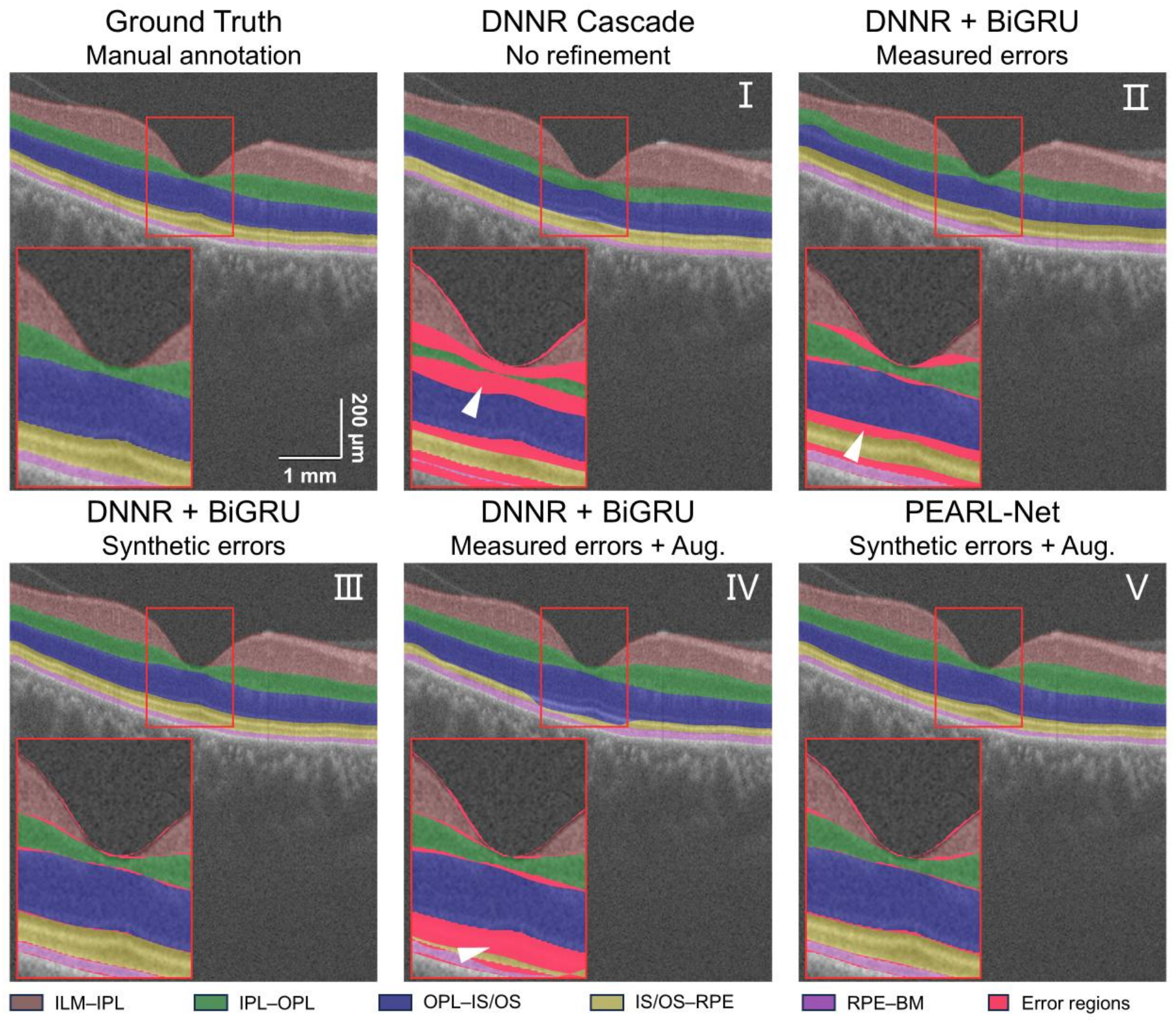
Synthetic-error-driven residual refinement markedly improves retinal boundary localization in a representative OCTA-500 B-scan. The top row shows the manual annotation, (I) the DNNR cascade without refinement, and (II) measured-error refinement without augmentation. The bottom row shows (III) synthetic-error refinement without augmentation, (IV) measured-error refinement with augmentation, and (V) synthetic-error refinement with augmentation (PEARL-Net). Red boxes indicate foveal regions displayed at twofold magnification. The horizontal and vertical scale bars represent 1 mm and 200 μm, respectively, and apply to all main images.

With synthetic-error training already included, joint image–boundary augmentation provided further improvements of smaller magnitude. Boundary MAE decreased from 1.1604 to 1.0478 pixels, and thickness MAE decreased from 1.3721 to 1.2023 pixels, representing reductions of 9.7% and 12.4%, respectively. The complete configuration achieved the highest Dice and the lowest values of all three error metrics, with significant differences from each alternative configuration in paired subject-level comparisons (*p* < 0.05; Table 3). These results identify synthetic-error supervision as the main contributor to performance gains, with joint image–boundary augmentation providing additional improvements.

### 3.3. Accurate layer thickness measurement across limited annotation budgets

To assess annotation efficiency, we compared the layer thickness measurement accuracy of PEARL-Net and existing pixel-wise segmentation methods across different annotation budgets. With two annotated training B-scans, PEARL-Net achieved a Dice score of 0.9089, a thickness MAE of 1.2040 pixels, and a thickness RMSE of 1.7452 pixels. U-Net and ReLayNet had significantly lower Dice scores (0.7426 and 0.7918) and higher errors on both thickness metrics (all *p* < 0.05). Although nnU-Net v2 achieved a significantly higher Dice score (0.9194; *p* < 0.05), PEARL-Net achieved 15.0% lower thickness MAE and 35.7% lower thickness RMSE (1.2040 versus 1.4168 pixels and 1.7452 versus 2.7151 pixels, respectively; both *p* < 0.05; Table 4). All nine pairwise comparisons with PEARL-Net at this budget were significant in the subject-level analysis (*p* < 0.05).

**Table 4.** Comparison with pixel-wise segmentation methods across annotation budgets on OCTA-500. Dice, thickness MAE, and thickness RMSE are reported for seven training budgets on 31,511 test B-scans from 85 subjects. Error metrics are expressed in pixels. Values are pooled across test B-scans. Bold values with asterisks indicate significant differences from PEARL-Net at the same annotation budget in two-sided paired Wilcoxon signed-rank tests at the subject level with Holm correction (*p* < 0.05). “ns” indicates *p* ≥ 0.05.

| **Training B-scans** | **PEARL-Net** |  |  | **U-Net** |  |  | **ReLayNet** |  |  | **nnU-Net v2** |  |  |
|  | **Dice** | **Thickness MAE (pixels)** | **Thickness RMSE (pixels)** | **Dice** | **Thickness MAE (pixels)** | **Thickness RMSE (pixels)** | **Dice** | **Thickness MAE (pixels)** | **Thickness RMSE (pixels)** | **Dice** | **Thickness MAE (pixels)** | **Thickness RMSE (pixels)** |
|---|---|---|---|---|---|---|---|---|---|---|---|---|
| 2 | 0.9089 | 1.2040 | 1.7452 | **0.7426<sup>\*</sup>** | **5.6784<sup>\*</sup>** | **8.2880<sup>\*</sup>** | **0.7918<sup>\*</sup>** | **4.1183<sup>\*</sup>** | **6.0663<sup>\*</sup>** | **0.9194<sup>\*</sup>** | **1.4168<sup>\*</sup>** | **2.7151<sup>\*</sup>** |
| 5 | 0.9085 | 1.2028 | 1.7478 | **0.8498<sup>\*</sup>** | **2.9945<sup>\*</sup>** | **4.7251<sup>\*</sup>** | **0.8395<sup>\*</sup>** | **3.1377<sup>\*</sup>** | **5.0005<sup>\*</sup>** | **0.9366<sup>\*</sup>** | 1.1101<sup>ns</sup> | 2.1166<sup>ns</sup> |
| 20 | 0.9129 | 1.1337 | 1.6422 | 0.9121<sup>ns</sup> | **1.5930<sup>\*</sup>** | **2.7244<sup>\*</sup>** | 0.9057<sup>ns</sup> | **1.9194<sup>\*</sup>** | **3.3200<sup>\*</sup>** | **0.9457<sup>\*</sup>** | **0.9444<sup>\*</sup>** | 1.7550<sup>ns</sup> |
| 40 | 0.9090 | 1.0795 | 1.5551 | **0.9267<sup>\*</sup>** | **1.3664<sup>\*</sup>** | **2.4280<sup>\*</sup>** | **0.9242<sup>\*</sup>** | **1.4073<sup>\*</sup>** | **2.2899<sup>\*</sup>** | **0.9460<sup>\*</sup>** | **0.9455<sup>\*</sup>** | 1.8221<sup>ns</sup> |
| 80 | 0.9152 | 1.0454 | 1.5239 | **0.9366<sup>\*</sup>** | **1.2560<sup>\*</sup>** | **2.2630<sup>\*</sup>** | **0.9351<sup>\*</sup>** | **1.3134<sup>\*</sup>** | **2.3270<sup>\*</sup>** | **0.9481<sup>\*</sup>** | **0.9094<sup>\*</sup>** | 1.6693<sup>ns</sup> |
| 160 | 0.9149 | 1.0671 | 1.5423 | **0.9394<sup>\*</sup>** | **1.2651<sup>\*</sup>** | **2.3448<sup>\*</sup>** | **0.9299<sup>\*</sup>** | **1.4805<sup>\*</sup>** | **2.7500<sup>\*</sup>** | **0.9521<sup>\*</sup>** | **0.8663<sup>\*</sup>** | **1.5992<sup>\*</sup>** |
| 256 | 0.9166 | 1.0609 | 1.5587 | **0.9414<sup>\*</sup>** | 1.1985<sup>ns</sup> | **2.3562<sup>\*</sup>** | **0.9420<sup>\*</sup>** | **1.1906<sup>\*</sup>** | **2.1368<sup>\*</sup>** | **0.9530<sup>\*</sup>** | **0.8368<sup>\*</sup>** | **1.5334<sup>\*</sup>** |

Across all seven annotation budgets, PEARL-Net had lower pooled thickness MAE and RMSE than U-Net and ReLayNet (Table 4). At the 256-scan budget, U-Net and ReLayNet produced fragmented layer labels in the magnified peripheral region, and nnU-Net v2 omitted most of the annotated retinal tissue. PEARL-Net delineated all five retinal regions as continuous bands across the same inset (Fig. 5).

**Figure 5.**
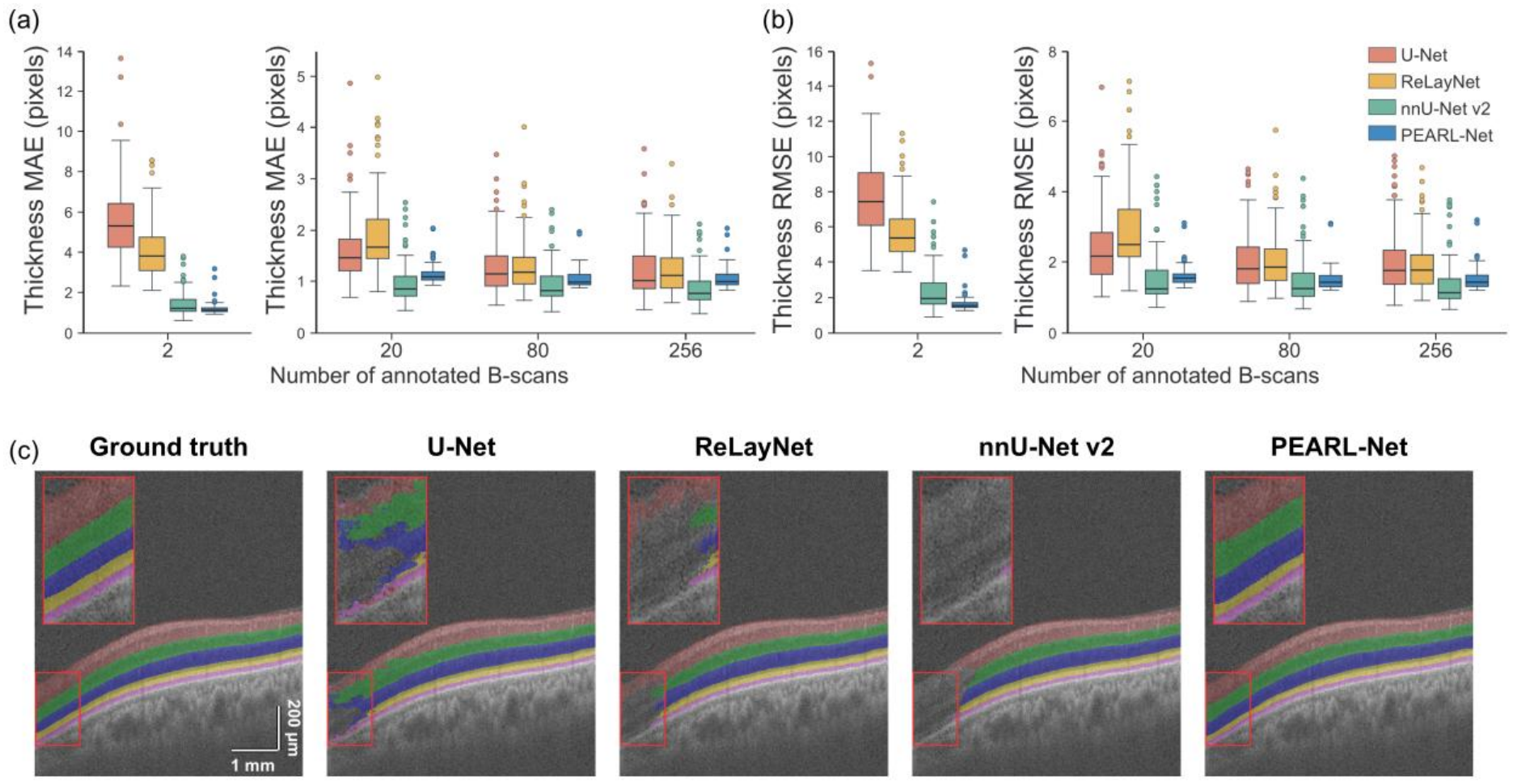
PEARL-Net maintains low layer thickness errors across limited annotation budgets and preserves retinal layer continuity. Panels (a) and (b) show subject-level distributions of thickness MAE and RMSE, respectively, for the four methods across four annotation budgets. Boxes represent interquartile ranges, central lines indicate medians, and whiskers extend to the most extreme observations within 1.5 interquartile ranges. Circles indicate outliers. Panel (c) shows a segmentation comparison at the 256-scan budget, where PEARL-Net preserves layer continuity in a challenging peripheral region while the other methods exhibit fragmented or missing layer labels. Red boxes indicate regions displayed at twofold magnification. The horizontal and vertical scale bars represent 1 mm and 200 μm, respectively.

The two-scan PEARL-Net model also achieved higher Dice and lower thickness MAE and RMSE than both graph-search methods in paired subject-level comparisons (*p* < 0.05; Table 5). Chiu’s method did not return a segmentation for eight B-scans. Its paired comparison used the 31,503 B-scans with successful outputs. These results demonstrate the high annotation efficiency of PEARL-Net in achieving accurate layer thickness measurements with limited annotations.

**Table 5.** Comparison with graph-search methods on OCTA-500. Dice, thickness MAE, and thickness RMSE are reported, with error metrics expressed in pixels. Rathke’s training count refers to 595 externally annotated Spectralis B-scans used to fit the released model; “/” indicates that Chiu’s method required no annotated B-scans for model training. Each paired comparison used matching valid B-scans for both methods. Asterisks indicate significant differences from two-scan PEARL-Net in two-sided paired Wilcoxon signed-rank tests at the subject level with Holm correction (*p* < 0.05).

| **Training B-scans** | **Graph-search method** | **Dice** | **Thickness MAE (pixels)** | **Thickness RMSE (pixels)** |
|---|---|---|---|---|
| 595 (external) | Rathke (2014) | 0.6790<sup>*</sup> | 1.6991<sup>*</sup> | 2.3747<sup>*</sup> |
| / | Chiu (2010) | 0.6865<sup>*</sup> | 4.4399<sup>*</sup> | 6.9942<sup>*</sup> |

### 3.4. Consistent performance across different training subjects

To assess sensitivity to training subject selection, we compared two PEARL-Net models trained on B-scans 40 and 200 from different healthy OCTA-500 subjects.

The two models achieved mean thickness MAEs of 1.3721 and 1.5024 pixels, boundary MAEs of 1.2117 and 1.1477 pixels, and boundary RMSEs of 1.6988 and 1.5858 pixels, respectively. No significant differences were detected between the two models for these error metrics in paired subject-level comparisons (*p* ≥ 0.05; Fig. 6). These results suggest that PEARL-Net achieves comparable segmentation performance when trained on B-scans from different subjects.

**Figure 6.**
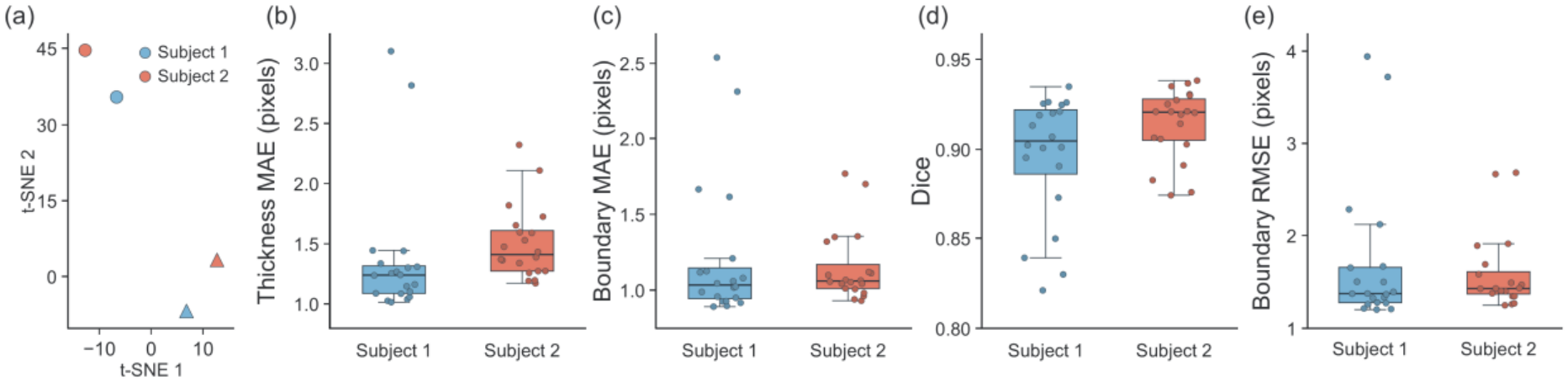
PEARL-Net shows comparable segmentation performance when trained on B-scans from different subjects. Panel (a) shows the t-SNE embeddings of the four training B-scans. Blue and coral denote Subject 1 (S1) and Subject 2 (S2), respectively, while circles and triangles indicate B-scans 40 and 200. Panels (b–e) show subject-level distributions of thickness MAE, boundary MAE, Dice, and boundary RMSE, respectively. Each point represents the metric value of one test subject. Both models were evaluated on the same 20 test subjects comprising 7,308 B-scans.

### 3.5. Effective segmentation across OCT datasets and scan extents

To assess the applicability of PEARL-Net across OCT datasets, imaging devices, and scan extents, we evaluated the framework in five external acquisition settings. Gray-intensity distributions and texture embeddings revealed differences in image appearance across datasets (Fig. 7a, b). In the t-SNE embedding, the sampled OCTA-500 B-scans formed a cluster separated from the external samples. Relative to OCTA-500, the gray-intensity distributions had the lowest Jensen–Shannon divergence for TowardPi (0.1663 bit) and the highest for JHU (0.2731 bit) (Fig. 7c).

**Figure 7.**
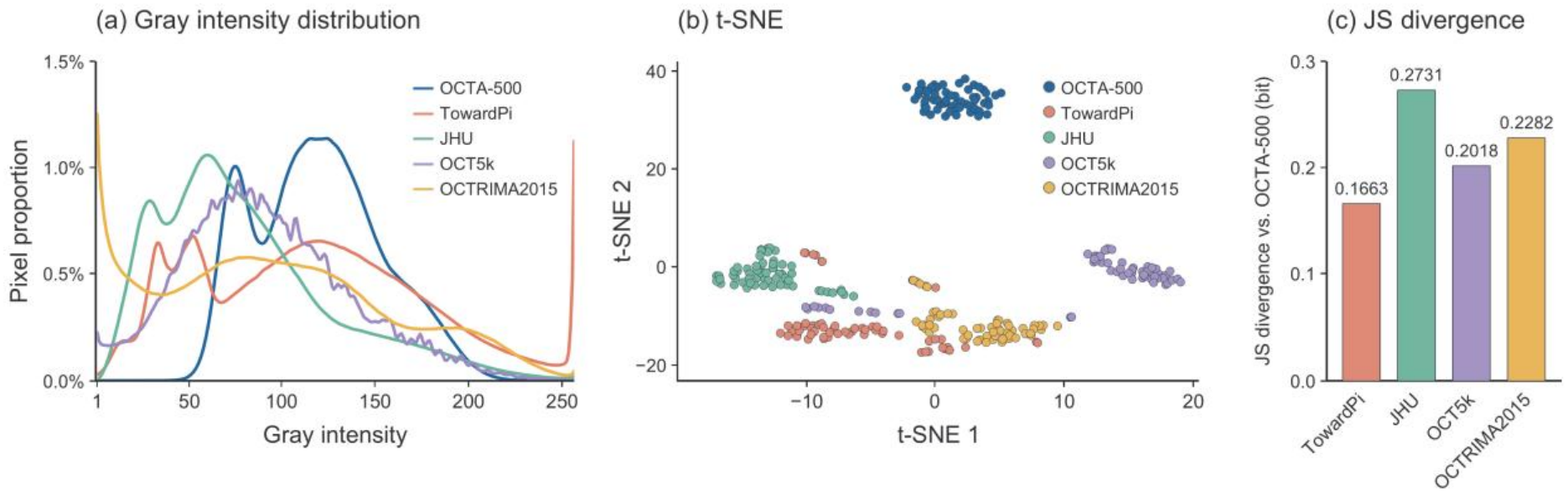
The evaluated OCT datasets exhibit differences in image intensity and texture characteristics. Panel (a) shows lightly smoothed retinal gray-intensity distributions, (b) shows t-SNE embeddings of image texture features, and (c) reports the Jensen–Shannon divergence of each external dataset’s original gray-intensity distribution relative to OCTA-500. Each point in (b) represents one B-scan. The analysis includes 60 B-scans from each of five dataset groups, with TowardPi comprising 6-mm and 24-mm scans.

We trained a separate PEARL-Net model for each of the five external settings using two annotated B-scans from that setting. In the TowardPi 24-mm example, the predicted layers followed the retinal contour across the wide scan, including around the foveal depression (Fig. 8). Across the five external settings, boundary MAE ranged from 1.1981 to 2.0450 pixels, and thickness MAE ranged from 1.4303 to 2.5171 pixels (Table 6). These results demonstrate that PEARL-Net can achieve accurate retinal layer segmentation across diverse OCT acquisition settings using only two annotated B-scans from each setting.

**Table 6.** Quantitative segmentation results on external OCT datasets. TowardPi 6 mm and 24 mm are evaluated as separate settings. The table reports the number of test B-scans, boundary MAE, boundary RMSE, Dice, and thickness MAE for each setting. Error measures are expressed in pixels.

| **Dataset / scan extent** | **Test B-scans** | **Boundary MAE (pixels)** | **Boundary RMSE (pixels)** | **Dice** | **Thickness MAE (pixels)** |
|---|---|---|---|---|---|
| TowardPi 6 mm | 90 | 2.0450 | 2.9865 | 0.8048 | 2.5171 |
| TowardPi 24 mm | 5 | 1.7056 | 2.3555 | 0.8061 | 1.9794 |
| JHU Healthy | 467 | 1.1981 | 1.8453 | 0.8662 | 1.4303 |
| OCT5k Healthy | 325 | 1.6721 | 5.6539 | 0.8915 | 1.9361 |
| OCTRIMA2015 | 78 | 1.3780 | 2.1528 | 0.8554 | 1.8247 |

**Figure 8.**
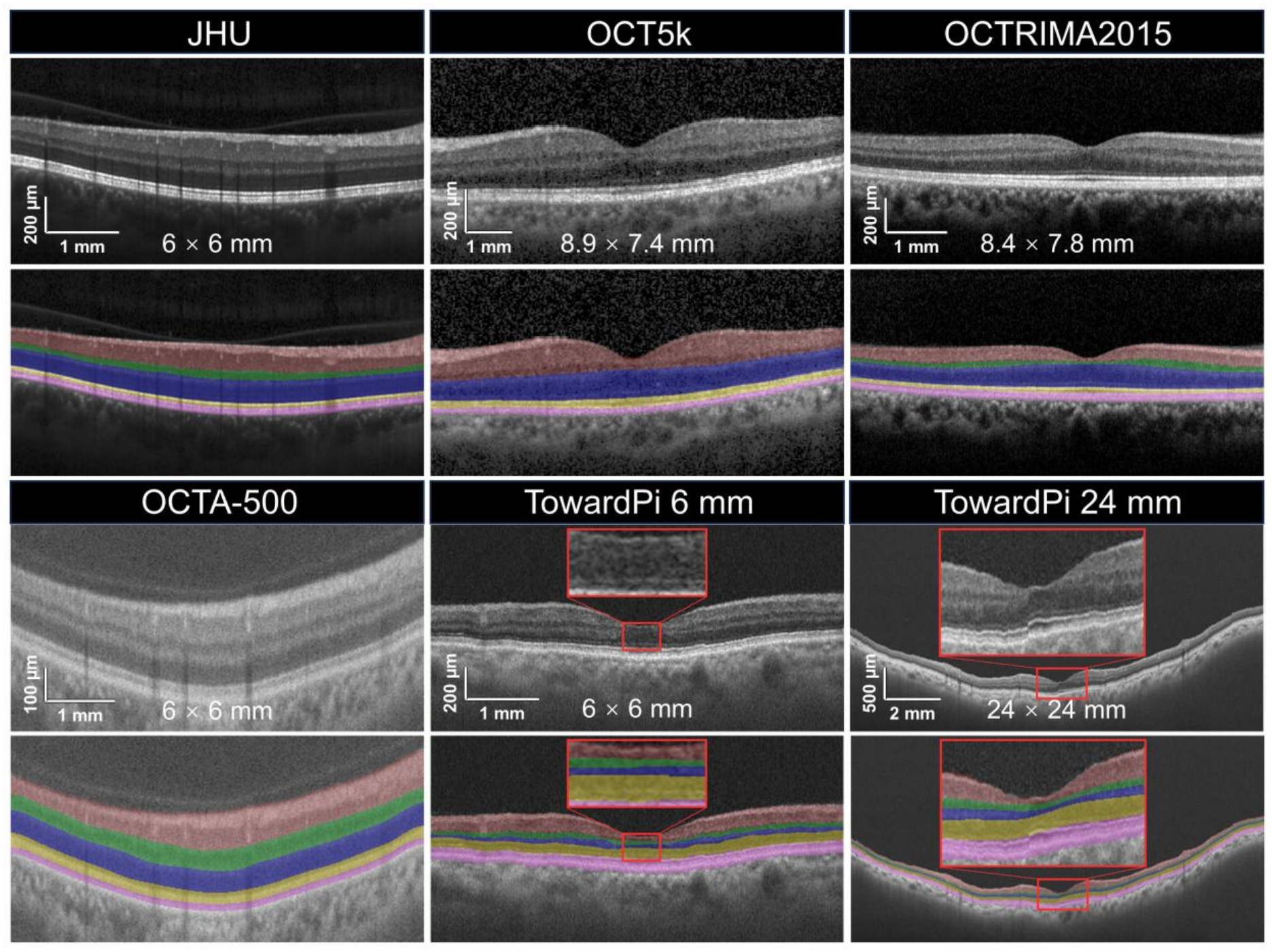
PEARL-Net effectively delineates retinal layers across diverse OCT datasets and scan extents using separately trained models. The upper group shows JHU, OCT5k, and OCTRIMA2015; the lower group shows OCTA-500, TowardPi 6 mm, and TowardPi 24 mm. Original B-scans appear above their corresponding segmentation results. Colored overlays represent the retinal regions defined for each dataset. Red boxes indicate foveal regions displayed at fourfold magnification in the TowardPi examples. Scan extents are reported before display cropping, and scale bars apply to the corresponding segmentation images.

### 3.6. Segmentation potential in pathological OCT scans

To explore the potential of PEARL-Net for retinal layer segmentation in pathological OCT scans, we evaluated a model trained on two annotated B-scans from one healthy subject across different retinal pathologies. In the diabetic retinopathy example, the predicted layers followed the sloping retinal contour and remained distinct (Fig. 9A). In the choroidal neovascularization example, the layer bands remained continuous through the foveal depression, with small regions of disagreement with the manual annotation (Fig. 9B). In the example from the other pathologies group, the predicted layers followed the pronounced change in retinal curvature (Fig. 9C). In the central serous chorioretinopathy example, disagreements were concentrated around a focal elevation in the outer retina (Fig. 9D). The age-related macular degeneration example showed a broader area of disagreement along the outer retinal boundary near the elevation (Fig. 9E).

**Figure 9.**
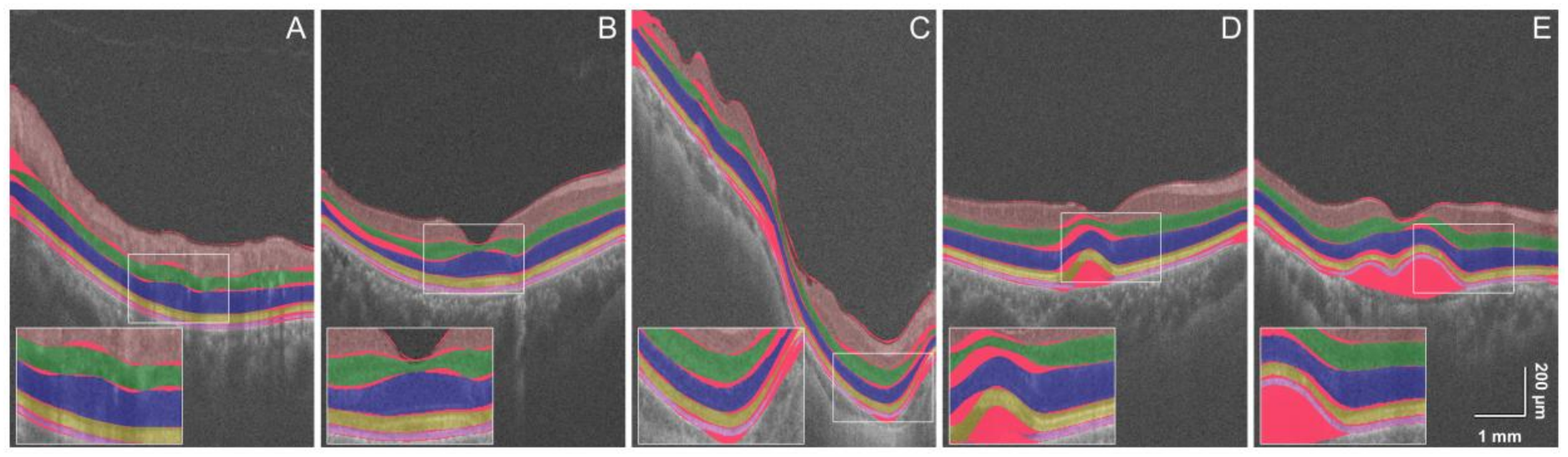
PEARL-Net trained on two annotated B-scans from one healthy subject shows potential for retinal layer segmentation in pathological OCT scans, although pronounced retinal deformation remains challenging. The panels show cases of (A) diabetic retinopathy, (B) choroidal neovascularization, (C) other pathologies, (D) central serous chorioretinopathy, and (E) age-related macular degeneration. White boxes indicate magnified regions. The horizontal and vertical scale bars represent 1 mm and 200 μm, respectively, and apply to all five main images.

Across the five pathology groups, the subject-averaged boundary MAE and RMSE were 3.795 and 5.072 pixels, respectively (Table 7). Choroidal neovascularization had the lowest boundary MAE (1.856 pixels), and central serous chorioretinopathy had the highest (6.160 pixels). The boundary MAE for age-related macular degeneration was 5.014 pixels. These results suggest that PEARL-Net trained on healthy scans has potential for retinal layer segmentation in pathological OCT scans, although challenging boundary conditions remain a limitation.

**Table 7.** Boundary localization errors of the two-scan model across OCTA-500 pathology groups. The table reports the number of subjects and B-scans and the MAE, standard deviation, and RMSE of boundary localization errors in pixels. Each subject contributed equally to the reported averages.

| **Pathology** | **Patients** | **B-scans** | **MAE (pixels)** | **Standard deviation (pixels)** | **RMSE (pixels)** |
|---|---|---|---|---|---|
| DR | 35 | 945 | 3.353 | 3.102 | 4.387 |
| CNV | 11 | 297 | **1.856** | **2.052** | **2.597** |
| Other pathologies | 96 | 2,591 | 3.287 | 2.876 | 4.279 |
| CSC | 14 | 378 | 6.160 | 5.602 | 8.262 |
| AMD | 43 | 1,161 | 5.014 | 5.318 | 6.996 |
| **Overall** | 199 | 5,372 | 3.795 | 3.590 | 5.072 |

## 4. Discussion

Accurate retinal layer segmentation is essential for quantitative OCT analysis. Under limited annotation, PEARL-Net substantially improves boundary localization over conventional column-wise regression and demonstrates advantages over pixel-wise segmentation methods in layer thickness measurement and structural continuity. Its low annotation requirement also facilitates adaptation to different OCT acquisition settings. These findings highlight the value of improving the utilization of limited complete boundary annotations for quantitative retinal analysis.

The effectiveness of PEARL-Net under limited annotation benefits from the complementary contributions of image diversity and localization error diversity. The performance degradation observed when training on measured errors from the two original B-scans suggests that the residual models may learn scan-specific rather than transferable correction patterns. Moreover, synthetic-error training without image augmentation outperformed measured-error training with augmentation, indicating that increasing image diversity alone does not necessarily provide representative residual supervision. Anatomical variations introduced by augmentation may alter coarse localization errors, making them less representative of those encountered during inference. Controlled boundary perturbations allow localization error patterns to be diversified and controlled independently of coarse predictions while retaining known correction targets. Joint image–boundary augmentation and synthetic-error training therefore address complementary aspects of training diversity, as supported by the superior performance of their combined configuration (Table 3).

Direct boundary regression combined with contextual refinement is well suited to the continuous layered organization of the retina. At the 256-scan annotation budget, PEARL-Net maintained continuous retinal layers in a challenging peripheral region where pixel-wise segmentation methods produced fragmented or missing labels (Fig. 5). Similar structural advantages of surface regression over pixel labeling have been reported previously (He et al., 2021). Retinal vessel shadows and local variations in signal quality can weaken boundary visibility and increase segmentation errors (Folio et al., 2012; Jammal et al., 2019), making reliable pixel classification more challenging. Rather than reconstructing retinal layers from individual pixel predictions, direct boundary regression explicitly represents retinal layers through their anatomical boundaries. Contextual residual refinement further exploits information from neighboring A-scans to compensate for ambiguous local image evidence, consistent with the importance of spatial relationship modeling in retinal segmentation (Li et al., 2021). Together, these strategies help preserve retinal layer continuity in regions with reduced boundary visibility.

The high annotation efficiency of PEARL-Net facilitates its adaptation to different OCT acquisition settings. With only two annotated B-scans, PEARL-Net achieved layer thickness measurement accuracy close to that obtained with 256 annotated B-scans (Table 4). Comparable performance across different training subjects further suggests that the effectiveness of two-scan training is not restricted to a particular subject (Fig. 6). Such annotation efficiency is particularly valuable given the variations in image appearance across OCT acquisition settings (Lu et al., 2025; Fig. 8). Rather than relying on a single model to generalize across acquisition settings, PEARL-Net enables setting-specific training with only two annotated B-scans, substantially reducing the annotation burden associated with model adaptation. Despite the greater anatomical variation associated with wide-field OCT (Guo et al., 2018), the preservation of retinal layer contours in 24-mm scans further suggests its potential for wider fields of view (Fig. 8), although validation on larger datasets is needed.

Despite these advantages, PEARL-Net has limitations in handling pathological anatomical alterations and efficiently processing OCT volumes. First, although the model trained on two annotated B-scans from one healthy subject generally preserved retinal layer contours in pathological images, larger local errors were observed near focal elevations in CSC and AMD (Fig. 9). Fluid-associated deformation and weak boundary contrast in CSC (Ruan et al., 2019), as well as altered retinal pigment epithelium–Bruch’s membrane relationships and outer retinal appearance in AMD (Fazekas et al., 2023; Sadda et al., 2018), may complicate boundary localization. The current augmentation and synthetic-error strategies were designed around healthy retinal anatomy and may insufficiently represent such pathological alterations. Moreover, fixed axial sampling windows may exclude target boundaries under substantial local deformation, potentially leading to error propagation during cascaded localization (Guo et al., 2018; He et al., 2021). Pathology-aware image and label generation (Huang et al., 2024) and adaptive axial sampling could help address these limitations. Second, multistage localization and refinement limit inference efficiency, motivating further optimization of the cascaded process for OCT volume analysis.

In summary, PEARL-Net further unlocks the potential of column-wise boundary regression under extremely limited annotation by enriching residual supervision and exploiting spatial context. Its ability to achieve accurate retinal boundary localization and layer thickness measurement with only two annotated training B-scans highlights the substantial potential of limited complete annotations. These findings open new possibilities for quantitative OCT analysis across diverse imaging settings with substantially reduced annotation requirements.

## Ethics statement

The use of clinical OCT data was approved by the Ethics Committee of the Second Affiliated Hospital, Zhejiang University School of Medicine (Approval No. 20261476).

## Data availability

The OCTA-500, JHU, OCT5k, and OCTRIMA2015 datasets used in this study are available through their respective original publications. The clinical OCT data acquired using the TowardPi system are not available for sharing due to institutional restrictions.

